# Silent neuroinvasion and lethal disease: a Collaborative Cross mouse model of peripheral St. Louis encephalitis virus infection

**DOI:** 10.64898/2026.12.16.774539

**Authors:** M. Arturo Flores Rodriguez, Hongwei Liu, Timothy Carroll, Amelia K. Pinto, Lark L. Coffey

## Abstract

St. Louis encephalitis virus (SLEV) is a mosquito-borne orthoflavivirus that re-emerged in the western United States in 2015. Most human infections are asymptomatic or mild, yet existing mouse models rely largely on immunodeficient animals, intracranial inoculation, or mouse brain-passaged virus, modeling only lethal neurovirulence. We inoculated genetically diverse Collaborative Cross (CC) mice subcutaneously with minimally passaged SLEV. CC 071 mice developed progressive neurologic disease reaching humane endpoints with infectious virus in the brain. By contrast, five CC recombinant inbred intercross (RIX) lines remained clinically normal while supporting viral RNA replication in blood, spleen, and draining popliteal lymph node and generating neutralizing antibody. SLEV RNA nonetheless reached the brain in four of five lines, and infectious virus was recovered from some clinically normal animals, dissociating neuroinvasion from disease. Neuroinvasion frequency (0/8 to 3/10 per line) was not explained by peripheral viral burden. Interferon pathway gene expression was inversely associated with SLEV RNA levels 3 dpi, consistently in direction across all six genes but significant for *Rigi* alone after correction for multiple comparisons. Comparing a historical 2003 SLEV strain with five post-2015 strains in CC RIX 024 × 023, the most recently isolated strains reached the highest draining lymph node RNA levels, although the historical strain was the most neuroinvasive overall. Collectively these CC lines span asymptomatic neuroinvasion to lethal encephalitis and show that host genetic background and viral strain each shape SLEV outcomes, providing a new clinically relevant tool for SLEV modeling.

**IMPORTANCE:** Most St. Louis encephalitis virus (SLEV) infections are asymptomatic, yet the virus is identified almost exclusively in patients with neurologic illness, so what separates controlled infection from encephalitis is unknown. Existing models primarily reproduce the lethal end. Genetically diverse Collaborative Cross mice infected by a mosquito-relevant route and dose reproduced the full range: one line developed fatal encephalitis, whereas five remained outwardly healthy though virus reached the brain in some mice. Neuroinvasion was not explained by peripheral viral burden, and higher early interferon alpha expression in brain accompanied protection. Among strains, the most recent genotype III California SLEV reached the highest draining lymph node levels, and neuroinvasion rose with isolation date among contemporary strains, although the historical strain was the most neuroinvasive overall. This model enables identification of the host and viral determinants that impact whether SLEV reaching the brain stays silent or causes disease.

## INTRODUCTION

St. Louis encephalitis virus (*Orthoflavivirus louisense*, *Orthoflavivirus*, *Flaviviridae*, SLEV) is a mosquito-borne human pathogen maintained in the Americas in an enzootic cycle between *Culex* mosquito vectors and avian reservoir hosts, with spillover into humans causing disease ranging from febrile illness to fatal encephalitis (1). First identified as the cause of an arbovirus outbreak in St. Louis, Missouri, US, in 1933 (2), SLEV produced sporadic activity and periodic outbreaks and was the leading cause of arboviral encephalitis in the US from the 1940s through the 1990s (1, 2). Historically, these were discrete events in which the virus was introduced locally, caused an outbreak, and then disappeared until the next introduction, likely via infected birds (3, 4). The pattern since 2015 differs. A 2015 outbreak in Phoenix, Arizona (5), was followed by spread into and throughout California, where the virus has since persisted between years, with increasing mosquito pool detections and human cases in most years (6, 7). Genetic tracing attributed this activity to genotype III, previously only detected in Argentina (5, 8, 9). Outside of Arizona and California, genotype III has subsequently been reported in mosquito pools and human cases in Texas (10, 11), and, in 2025, in mosquitoes in Colorado (12). This shift from episodic SLEV introduction to interannual persistence, accompanied by expanding geographic range, raises the question of how re-emergent SLEV differs in ways relevant to human health. Because no specific treatment or vaccine exists and mosquito control remains the primary public health intervention, characterizing these changes is important to informing surveillance and vector control, which in turn requires a model of human disease in which the range of SLEV disease phenotypes and different SLEV strains can be compared directly.

SLEV disease follows a pattern typical of many arboviruses, with most infections remaining asymptomatic. A subset of infections produce a self-limiting febrile illness characterized by headache, nausea, and body aches that is indistinguishable from other arboviruses like West Nile virus (WNV). In rare cases, SLEV invades the central nervous system (CNS) and causes encephalitis or meningitis, with mortality rising sharply among elderly and immunocompromised patients (13, 14). Mouse models are essential for defining the determinants of this spectrum and for evaluating countermeasures, but existing models capture only its severe end. Most rely on mice lacking the interferon-α/β receptor (IFNAR) or both type I and type II interferon signaling (15), removing an antiviral pathway critical to controlling flavivirus dissemination, or on approaches that force neurovirulence via intracranial inoculation or virus passaged through suckling mouse brains (16, 17). Immunocompetent C57BL/6 mice support SLEV infection and neuroinvasion following peripheral challenge (18), but as a single inbred genotype they model only one host background and do not reproduce the range of outcomes seen in human infection. The Collaborative Cross (CC), a panel of recombinant inbred mouse lines derived from eight genetically diverse founders, was developed to address this limitation and has been applied extensively to neuroinvasive flaviviruses. CC mice recapitulate the spectrum of WNV outcomes observed in humans, spanning resistance through lethal neuroinvasive disease (19), and have been used to define *Oas1b* (a mouse 2’-5’-oligoadenylate synthetase paralog that acts as a dominant flavivirus restriction factor)-dependent and -independent transcriptional programs (20) and immune correlates of protection from WNV neuroinvasion that are not apparent in C57BL/6 mice (21). CC mice have also resolved host genetic control of Zika virus replication, clinical severity, and brain pathology independently of *Oas1b* (22), and identified an *Irf3* variant underlying the broad flavivirus susceptibility of CC 071 (23). For Powassan virus (POWV), CC lines display susceptibility ranging from complete resistance to uniform lethality, with phenotypes largely concordant across neuroinvasive flaviviruses with some virus-specific exceptions (24). Studies from other virus families have generated disease phenotypes in CC unobtainable in conventional inbred strains. CC screens yielded the first immunocompetent model of chikungunya virus neuroinvasion, in which young adult CC 041 mice consistently develop CNS infection and neurological signs after peripheral inoculation, in a manner dependent on the viral strain used and absent from neuroinvasion-resistant C57BL/6J mice (25). While C57BL/6 mice uniformly succumb to early-onset hepatitis within days of Rift Valley fever virus challenge, screening of CC lines after peripheral footpad inoculation identified CC 057, which clears peripheral virus but develops consistent late-onset encephalitis, the first such model following peripheral challenge (26); this divergence in disease manifestation has since been exploited to test vaccine protection against both outcomes (27). Similarly, CC lines infected with mouse-adapted Ebola virus range from complete resistance to lethal hemorrhagic fever with prolonged coagulation times, reproducing hallmarks of human disease absent from standard mouse models (28); subsequent work defined transcriptional correlates of tolerance versus lethality that predict outcome in human patients (29) and mapped susceptibility loci including Trim5 (30). These precedents indicate that CC can resolve the milder and subclinical outcomes that dominate human flavivirus infection, and we therefore applied it to study SLEV.

## MATERIALS AND METHODS

### Biosafety and Animal Care

All SLEV work was performed under biosafety level 3 (BSL-3) conditions at the University of California, Davis, under Biological Use Authorization #R1863. All mouse studies were performed under the University of California, Davis IACUC approved protocols #23308 and #24862.

### Viruses and cells

SLEV strain stocks were previously isolated from California mosquito pools (31) and are named according to year and subgenotype within genotype III (32). These strains include: 2003_V (GenBank Accession: PX678850.1), 2015_IIIc (MN233327.1), 2016_IIId (MN233315.1), 2017_IIIa (MN233313.1), 2022_IIId (PX678851.1), 2023_IIIa (PX678852.1), and 2023_IIId (PX678853.1). All contemporary (post-2015) strains belong to genotype III and to different subgenotypes including IIIa, IIIc, and IIId, while the historic (2003) strain belongs to genotype V. The 2003_V strain was included as a historical representative prior to the 11-year absence of SLEV from California, while all the contemporary strains are re-emerging SLEV. All virus stocks were sequenced prior to use in mice. Heat-inactivated virus was prepared by treating 2015_IIIc for 30 minutes at 56°C. All virus stocks were titrated on African green monkey kidney Vero cells (Vero, CCL-81, Manassas, VA). Vero cells were grown in Dulbecco’s Modified Eagle Media (DMEM, Thermo Fisher Scientific, Waltham, Massachusetts) supplemented with 5% Fetal Bovine Serum (FBS, Thermo Fisher Scientific, Waltham, Massachusetts) and 1% of 10,000 U Penicillin/Streptomycin (Thermo Fisher Scientific, Waltham, Massachusetts) at 37°C and 5% CO_2_.

### Mice

CC 071 and CC RIX mice were generated and provided by the Systems Genetics Core Facility (SGCF) at the University of North Carolina (33–35). Triads of CC mice were used to generate CC RIX mice F1 hybrids, which were maintained at the highest health status barrier facility for breeding. The SGCF conducts yearly quality control genotyping. Individual ear punches from all mice were archived in our study. Mice were housed in groups of up to four per cage in an animal BSL-3 facility under a 12:12-hour light-dark cycle in cages containing sterile bedding and were provided with sterile Teklad 2918 rodent chow and autoclaved water *ad libitum*. Because litter sizes vary, experiments were conducted in batches, resulting in unequal group sizes. Both sexes were included in every group with near even sex distribution.

### Mouse inoculations and clinical assessments

Eight-to-12 (CC RIX F1s) or -14 (CC 071) week-old male and female mice were acclimated for 7 days after receipt from the SGCF. Mice were inoculated subcutaneously (SC) in the rear right footpad with 10 ul containing 100 plaque forming units (PFU) of SLEV or Vero cell culture media, which served as the mock inoculum. This virus dose was selected to approximate a mosquito-delivered SLEV inoculum (36). Mice were anaesthetized using isoflurane prior to daily weight measurements and blood collections. Blood was collected on alternating days via submandibular cheek bleed for RNAemia quantification, with mice in each group assigned to one of two staggered schedules so that no mouse was bled on consecutive days. Both schedules were represented within every virus strain and CC line group, so RNAemia values at 2 and 3 dpi within a group derive from different subsets of animals rather than from repeated measurements of the same mice. Mice were scored daily without blinding for clinical signs on a six-point scale, with the score reflecting the most severe sign observed: 0, no clinical signs; 1, ruffled fur; 2, hunching; 3, limb weakness; 4, limb paralysis; 5, paralysis with moribund state. Mice scoring 4 remained ambulatory and able to reach food and were therefore not euthanized unless they also fell to 80% of starting weight; mice reaching a score of 5 were euthanized immediately. The mean clinical score for all mice in a group is reported.

### Mouse blood processing, euthanasia, and tissue collection and processing

Whole blood was immediately diluted 1:10 in DMEM. After dilution, blood was centrifuged at 12,000 g for 2 minutes, followed by storage at -70°C. At the time of necropsy, mice were euthanized via isoflurane overdose, and blood was collected from every mouse via submandibular cheek bleed. For CC RIX F1 mice, animals were randomly assigned at the start of the experiment to cohorts euthanized at 3, 7, or 30 days post inoculation (dpi). After euthanasia, mice were perfused with 20 ml of sterile phosphate buffered saline (PBS, Thermo Fisher Scientific, Waltham, Massachusetts) to remove circulating virus and viral RNA, and the popliteal lymph node, spleen, and brain were collected. Necropsy tools were placed in 10% bleach and then rinsed with 70% ethanol between animals to limit cross-contamination. Tissues were placed into pre-weighed tubes with a 5-mm glass bead (Thermo Fisher Scientific, Emeryville, CA) and 500 ul DMEM was added. Tissues were homogenized at 30 Hz for 4 minutes in a TissueLyser (Retsch, Haan, Germany), and centrifuged at 10,000 g for 2 minutes, followed by storage at -70°C.

### SLEV genome quantification

Tissues or mouse blood were thawed at room temperature, and 100 ul of the 500 ul tissue homogenate or 100 ul blood were used for RNA extraction. RNA extraction was conducted using manufacturer’s instructions for the MagMax Viral RNA Extraction Kit (Thermo Fisher, Emeryville, CA, USA) and a MagMax Express 96 system. Total RNA isolated was suspended in 90 ul buffer and quantified using qRT-PCR. For qRT-PCR, Taqman Fast Virus 1-Step Mastermix and SLEV-specific primer set (37) (Forward - SLE2420, CTGGCTGTCGGAGGGATTCT, Reverse - SLE2487c, TAGGTCAATTGCACATCCCG, Probe - SLE2444-probe, FAM-TCTGGCGACCAGCGTGCAAGCCG-BHQ) was used with 3.2 ul TE Buffer, 0.6 ul of 20 um forward primer, 0.6 ul of 20 um reverse primer, and 0.2 ul of 20 um probe, 5 ul of Fast Mix and 10 ul of RNA. The cycling conditions were 50°C for 5 minutes, 95°C for 20 seconds, and 40 cycles of 95°C for 3 seconds followed by 60°C for 30 seconds. Cycle threshold (Ct) values were converted to log_10_ RNA genome copies using standard curves. A synthetic SLEV RNA (ATCC, Manassas, Virginia, Product #VR-3236SD) was used to generate the standard curve, and SLEV RNA levels are reported as log_10_ SLEV genome copies/ml of blood or log_10_ SLEV genome copies/mg of tissue. Samples were extracted once and assayed in technical triplicates. Triplicate measurements were averaged after conversion to RNA genome copies per ml. Negative control samples from mock infected mice were included in each qRT-PCR run. Samples with only one replicate producing a Ct <40 were reported as negative. The limit of detection (LOD) was set by the least concentrated standard curve point producing a Ct <40, averaged across qRT-PCR plates; because this point varied slightly between plates, the mean across plates is the value plotted. Because this Ct is converted to genome copies per ml or mg using the volume or mass of sample extracted, the resulting LOD depended on how much material was available: it was 0.4 log_10_ genome copies/ml or mg when the full input could be extracted and 0.9 log_10_ genome copies/ml or mg when less sample was available. Mean LODs for each experiment are reported in the figure legends. Samples with a Ct > 40 that were not above the LOD were reported as negative and were excluded from group means, from the regression models, and from the ANOVAs of RNA level. They were retained in the binary analyses of detection frequency, in which they count as negative. Plotting conventions for these samples are stated in each figure legend.

### SLEV titrations

Titers of SLEV strain stocks and brain tissues were quantified by plaque assays using Vero cells. The presence of infectious virus in strain stocks and tissue samples was detected via serial tenfold dilutions of stocks or homogenized brain sample inoculated onto confluent monolayers of Vero cells in 6-well plates. For all samples, 300 ul of inoculum was adsorbed to cells for 1 hour at 37°C with 5% CO_2_ with gentle rocking every 15 minutes. After 1 hour of adsorption, an agarose-based overlay containing nutrient medium, 0.5% agarose, and 3% bicarbonate (Sigma Aldrich, St. Louis, MO, USA) was added. After 5 days of incubation at 37°C and 5% CO_2_ a second overlay with an additional 3% neutral red (Sigma Aldrich, St. Louis, MO, USA) was added. On day 7, plaques were visualized and enumerated to determine the titer in log_10_ in PFU/ml. Each titration was performed in duplicate, and the mean value is reported. The assay LOD was 0.5 log_10_ PFU/ml for stocks, and 1.5 log_10_ PFU/mg for brain.

### Plaque reduction neutralization test (PRNT_80_) to measure SLEV neutralizing antibody titers

Neutralizing antibody levels in blood from CC RIX mice at 30 dpi were measured. A 1:10 dilution of serum in DMEM was used. Serum was heat inactivated at 56°C in a water bath for 30 minutes. Then, 150 ul of DMEM was added to a 96-well plate and serial 2-fold dilutions of serum were added to the plate. The homologous viral stock for each strain was diluted to 80 PFU/ml and 150 ul was added to each serum dilution. The virus-serum mixtures were incubated at 37°C and 5% CO_2_ for 1 hour, after which 125 ul of the mixture was added to 12-well confluent Vero cell plates and allowed to adsorb for 1 hour at 37°C and 5% CO_2._ After 1 hour of adsorption, an agarose-based overlay containing nutrient medium, 0.5% agarose and 3% bicarbonate (Sigma Aldrich, St. Louis, MO, USA) was added. After 5 days of incubation at 37°C and 5% CO_2_, a second overlay with an additional 3% neutral red (Sigma Aldrich) was added. On day 7, plaques were visualized and enumerated to determine neutralizing antibody titers. The inverse of the serum dilution that neutralized 80% of the plaques compared to the stock virus positive control was reported. Each PRNT_80_ was performed in duplicate, and the mean value is reported. The limit of detection of the assay was 20. Samples that showed <80% neutralization at a dilution of 20 are reported at 20.

### Interferon pathway gene expression

RNA from tissue samples was extracted via the MagMax Viral RNA Extraction Kit (Thermo Fisher) and a MagMax Express 96 System. cDNA was synthesized using up to 2 ug of total RNA measured via Nanodrop (Thermo Fisher) using the Applied Biosystems High-Capacity cDNA Reverse Transcription Kit (Applied Biosystems, Waltham, MA, USA). Each reaction contained 2 ul 10X RT Buffer, 0.8 ul 25X dNTP Mix, 2.0 ul 10X RT Random Primers, 1.0 ul Multiscribe Reverse Transcriptase, 4.2 ul nuclease-free water, and 10 ul RNA sample. Reverse transcription was performed using an ABI 9800 Fast Thermal Cycler (Applied Biosystems), and the following cycling conditions: 25°C for 10 minutes, 37°C for 120 minutes, 85°C for 5 minutes, and then a hold for 4°C. Synthesized cDNA was used for RT-PCR with previously published primers and probes for target genes of interest (**Table 1**) and used with PowerUp SYBR Green Master Mix (Applied Biosystems). Each reaction contained 5 ul PowerUp SYBR Green Master Mix, 2 ul of 10 uM each forward and reverse primers, 1 ul of nuclease-free water, and 2 ul of cDNA from samples. RT-PCR was performed in triplicate on an Applied Biosystems ViiA 7 Real-Time PCR System using the following conditions: 1 cycle of 50°C for 2 minutes, 1 cycle of 95°C for 2 minutes, 40 cycles of 95°C for 1 second followed by 60°C for 30 seconds. All targets were validated via a dissociation/melt curve. Gene expression was analyzed using the 2^-ΔΔCt method using *Actb* as the housekeeping gene and mock-inoculated mice as controls. Each set of cohorts (3 dpi, 4 dpi, and 7 dpi) were compared to mock-inoculated mice sacrificed at identical time points. Mock-inoculated mice were run alongside SLEV-inoculated mice plates using the same reagents. *Actb* and all target genes were stable in mock mice across experiments. The mean of triplicate measurements is reported.

**Table 1.**
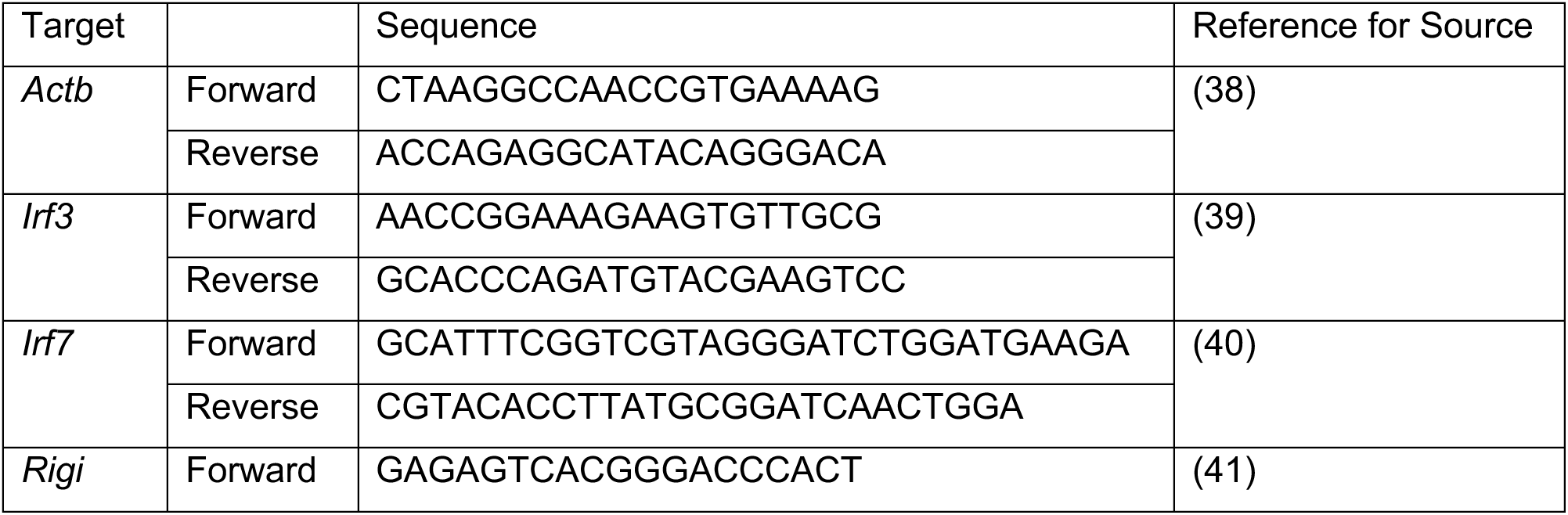
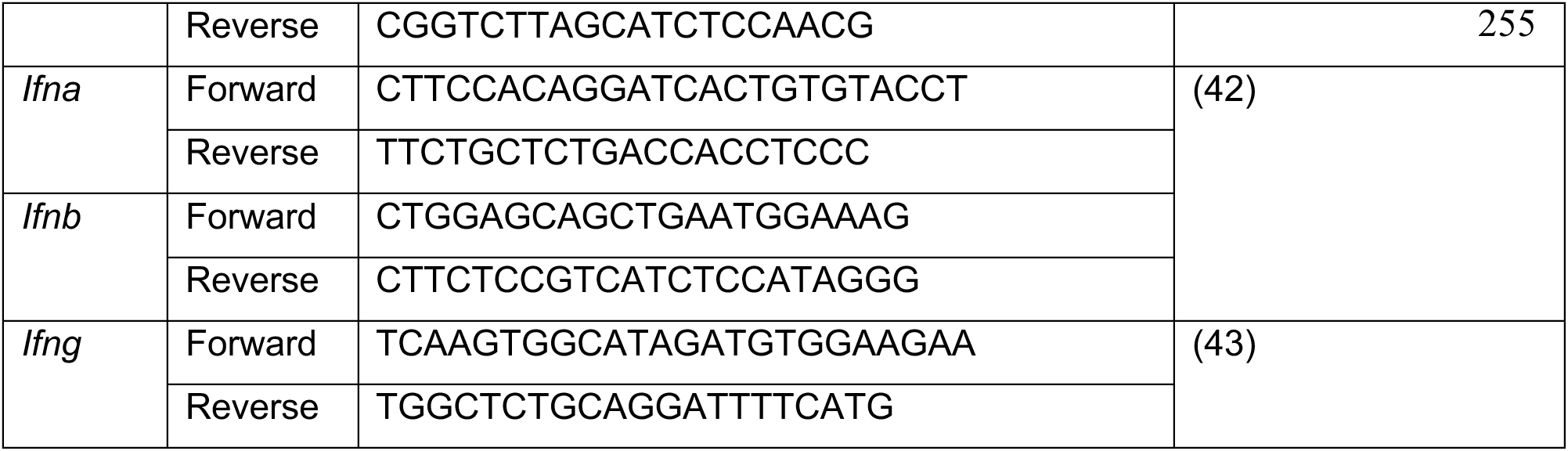
Primers used for innate immune gene expression RT-PCR.

### Regression models

For each gene, an ordinary least squares (OLS) linear regression was fitted to data from individual animals with gene expression level as the dependent variable and mean SLEV tissue RNA level as the continuous predictor using the following relationship: gene ∼ categorical factors + SLEV RNA level. The adjusted slope is reported as the coefficient for RNA in the full model: that is, the change in gene expression per one-unit increase in RNA with the categorical factors held constant. Its p-value comes from the two-sided t-test of that coefficient. The partial R² is the proportion of residual variance after accounting for the categorical factors that SLEV RNA explains, calculated as t² / (t² + residual degrees of freedom). The unadjusted slope and R² are derived from a simple linear regression of gene expression on SLEV RNA that ignores all categorical factors; this is represented as the black line regression panel data. Each animal contributed up to three tissues, which were entered as separate observations (n=59 to 60 observations from 20 mice at 3 dpi and n=107 to 121 at 7 dpi, depending on gene). Tissue and CC RIX line were included as fixed categorical factors, but mouse identity was not modeled as a random intercept, so observations from the same animal are not independent.

### Statistical Assessments

Statistical analyses for all data excluding the regression models were performed in GraphPad Prism version 11.1.0. Body weight, clinical scoring, and viremia and viral RNA (RNAemia) levels were analyzed via repeated measures ANOVA between days and mixed effects two-way ANOVA between SLEV strains. Analyses of SLEV RNA levels and infectious viral titers were conducted on log_10_ transformed values. Gene expression analyses were conducted via the 2^-ΔΔCt method for fold-change expression compared to samples from mock-inoculated mice. Changes in immune gene expression were compared using two-way ANOVA / mixed-effects model with Šídák’s correction for multiple comparisons and six comparisons per family. Neuroinvasion frequencies, which are proportions rather than continuous measurements, were compared across groups by the Fisher-Freeman-Halton exact test, with Fisher’s exact test for pairwise contrasts. The increase in neuroinvasion frequency with year of isolation among contemporary strains was assessed by the Cochran-Armitage test for trend; the per-year odds ratio was estimated separately by logistic regression with year of isolation as a continuous predictor. For the regression models, Claude Sonnet 5.5, Anthropic; accessed via claude.ai in November 2026 was used to write Python code using NumPy, SciPy, and Matplotlib to fit linear regression models using raw data. The authors defined the models and figure formats, reviewed and verified all outputs, and take full responsibility for the content. Claude was not used to generate or alter data.

### Data availability

All raw data are available in Supplementary File 1.

## RESULTS

### Collaborative Cross 71 (CC 071) mice inoculated with SLEV developed severe neuroinvasive disease

Until recently, mouse models of SLEV were restricted to IFNAR knockout or AG129 mice, which lack an intact interferon response (15, 44). We therefore sought to develop an immunocompetent model beginning with CC 071 mice, which are highly susceptible to the related neuroinvasive orthoflaviviruses WNV and POWV. We also compared historical (2003) and contemporary (2015, 2016, 2017) SLEV strains in CC 071 mice to determine whether virus strain influences disease phenotype. We monitored weight loss and clinical signs of disease for 9 dpi and measured viral RNA levels in blood every other day and in tissues at 9 dpi (**Figure 1A**). Infectious virus levels in brain tissue were additionally evaluated using titrations.

**Figure 1.**
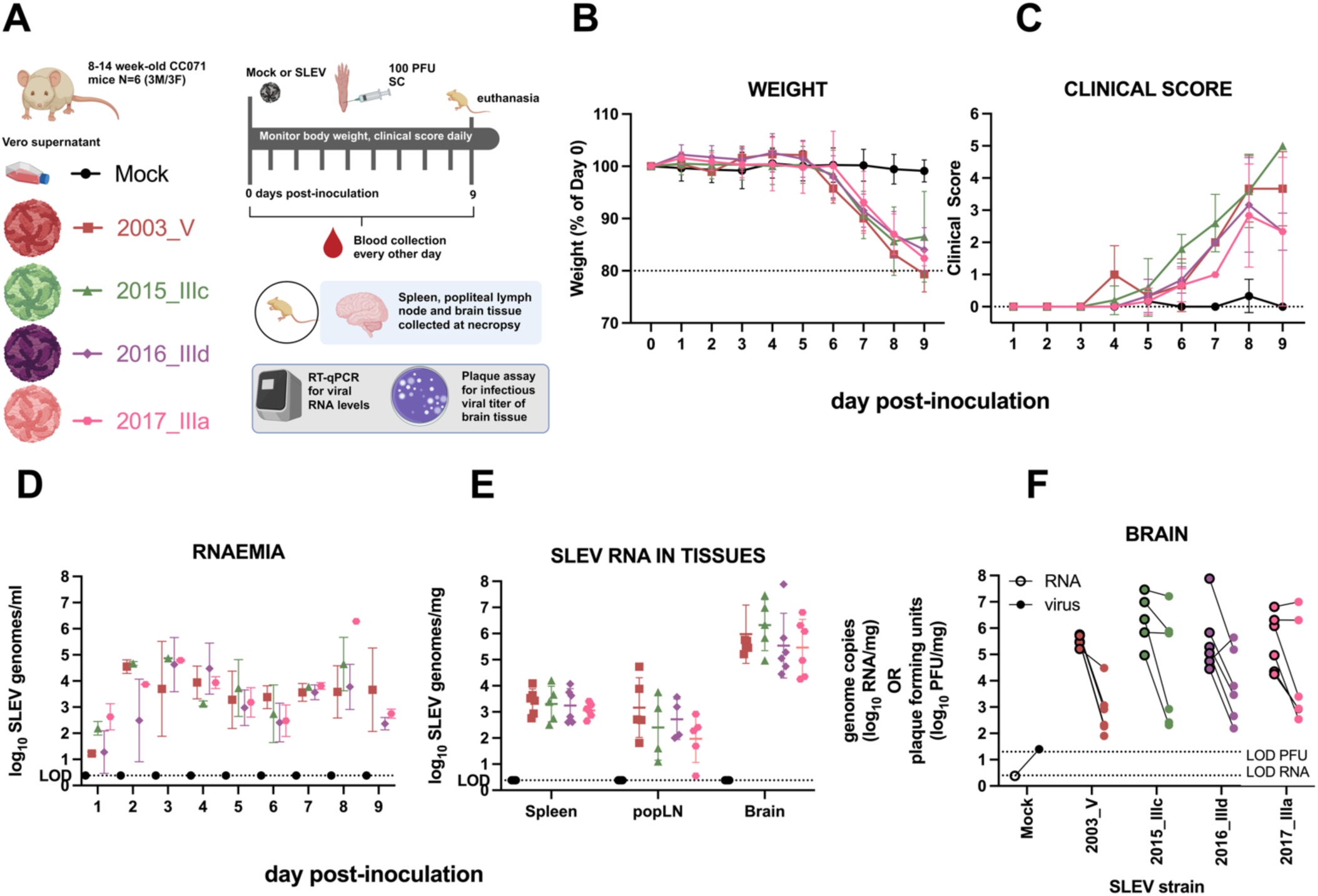
SLEV in CC 071 mice. (**A**) **Schematic of study design** for historic or contemporary SLEV- or mock-inoculation of age- and sex-matched CC 071 mice showing sample collection, disease assessments, and virology metrics. Clinical signs of disease evaluated included ruffled fur, hunching, impaired movement, and paralysis, (**B**) **Mean weight change**, (**C**) **Mean clinical scores**, (**D**) **Mean viral RNA levels in blood** (RNAemia) and (**E**) **Individual mouse viral RNA levels in tissues** 9 dpi, and (**F**) **Matched sample viral RNA and infectious virus levels in brain**, 9 dpi. Each dot in B, C, and D show means for the entire cohort; each dot in E and F shows mean measurements for one animal. Error bars show standard deviations. The dotted line in B shows the euthanasia endpoint. The dotted line in C shows a 0, a healthy mouse score. The LOD for RNAemia and RNA in tissues is shown at the dotted line in D, E, and F and was 0.4 log_10_ genome copies/ml. The LOD of the SLEV titration in F was 1.5 log_10_ PFU/mg. Each group comprised 6 mice, 3 males and 3 females. Data shown are from 1 experiment. No statistical designations are shown given there were no statistically significant differences in weight, clinical score, RNAemia, tissue RNA or infectious virus brain levels between groups of mice inoculated with different SLEV strains (p>0.05, mixed effects 2-way ANOVA). popLN is popliteal lymph node.

All groups of SLEV-inoculated CC 071 mice lost weight over the 9-day observation period, whereas mock-inoculated mice maintained their weight (**Figure 1B**). Group mean weights at 9 dpi ranged from approximately 79% of starting weight for 2003_V to approximately 86% for 2015_IIIc, so not every group mean fell to the 80% euthanasia criterion; that criterion was applied to individual animals rather than to group means. Additionally, all groups of SLEV-inoculated mice developed clinical scores that increased over time and peaked for most strains at 8 dpi (**Figure 1C**) while mock-inoculated mice had scores near 0 across the 9-day study period. All four SLEV strains caused progressive clinical disease, with signs first appearing at 4-5 dpi and advancing to limb weakness, paralysis, or moribundity by the end of the 9-day observation period, although some 2016_IIId and 2017_IIIa animals had not reached the moribund category by 9 dpi. Mock-inoculated mice remained free of signs apart from transient ruffled fur (**Supplementary Figure 1**). All SLEV-inoculated mice developed detectable SLEV RNAemia from 1-8 or 1-9 dpi (**Figure 1D**). By contrast, a separate cohort of CC 071 mice inoculated with 100 PFU of heat-inactivated 2015_IIIc had RNAemia near or at the limit of detection (**Supplementary Figure 2A**), demonstrating that RNAemia reflects productive viral infection rather than inoculum decay. Viral RNA was detected in the spleen, popliteal lymph node, and brain of every SLEV-inoculated mouse (**Figure 1E**). No mock-inoculated mice had detectable SLEV RNA in blood or tissue. To evaluate whether detection of SLEV RNA in the brain coincided with infectious SLEV, we performed plaque assays from brains of all SLEV-inoculated CC 071 mice. Infectious SLEV was detected above the plaque assay limit of detection of 1.5 log_10_ PFU/mg in every mouse, with a range from 1.9-7.2 log_10_ PFU/mg (**Figure 1F**). We measured 1-4 log_10_ more SLEV genome copies compared to infectious virus titer for most brains. There were no significant differences in mean weight, clinical score, RNAemia, or tissue titers 9 dpi between any of the SLEV strains in CC 071 mice (p>0.05, mixed effects 2-way ANOVA). No differences in clinical score or viral RNAemia or tissue RNA magnitudes were observed between sexes (p>0.05, mixed effects 2-way ANOVA). These data establish CC 071 as a highly susceptible model of SLEV disease in which every animal developed neuroinvasion and progressive disease, with most requiring euthanasia within the 9-day observation period. We also observed similar magnitudes and kinetics of viral RNA in blood, spleen, draining lymph node, and infectious virus in the brain, irrespective of SLEV strain.

### Collaborative Cross recombinant inbred intercross mice (RIX) inoculated with SLEV developed subclinical disease with variable neuroinvasion

Having established that CC 071 are highly susceptible to severe neuroinvasive SLEV disease, we next screened CC RIX lines to identify a background that develops non-lethal disease. We selected 5 CC RIX lines (004 × 017, 005 × 001, 011 × 004, 024 × 023, and 041 × 012) that were previously identified as WNV-susceptible (19). We inoculated all 5 CC RIX lines with 100 PFU of 2015_IIIc, the contemporary strain that produced the most uniform brain SLEV RNA levels in CC 071 mice (**Figure 1E**). Separate cohorts of CC RIX 024 × 023 mice inoculated with 100, 1,000, or 10,000 PFU of 2015_IIIc showed no significant differences in kinetics or magnitude of RNAemia (p>0.05, Repeated Measure ANOVA) or tissue titers in spleen or brain (p>0.05, two-way ANOVA) (**Supplementary Figure 2B-C)**, indicating no dose effect within the range of doses tested. Mice were monitored for 30 dpi for weight loss and clinical signs. Separate cohorts were euthanized at 3, 7, and 30 dpi for measurement of RNAemia and tissue viral RNA levels (**Figure 2A**).

**Figure 2.**
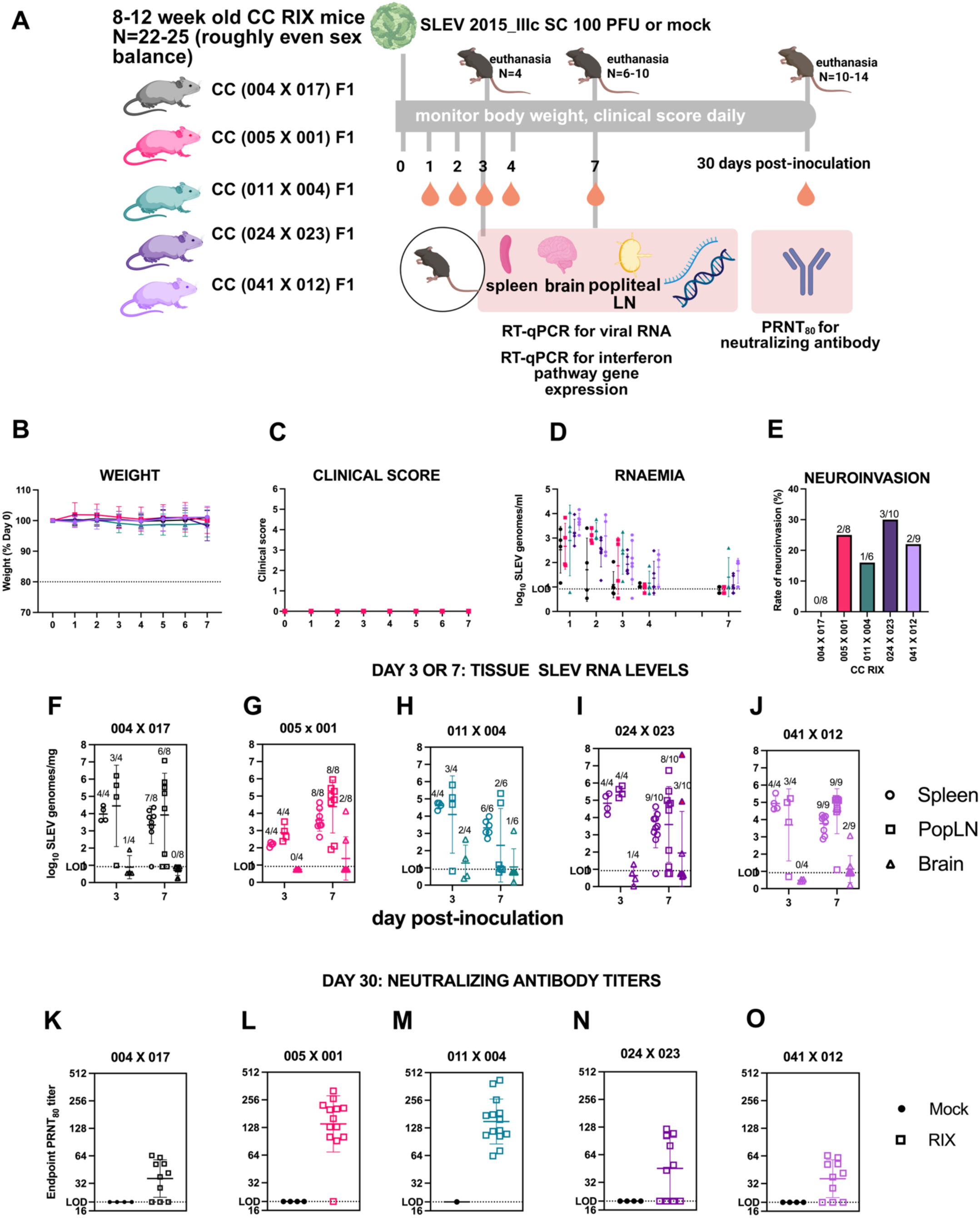
SLEV infection in CC RIX mice. (**A**) **Schematic of study design** for contemporary (2015) SLEV- or mock-inoculation of CC RIX mice showing sample collection, disease assessments, and virology metrics. Five lines of CC RIX mice were inoculated with 100 PFU of SLEV 2015_IIIc in the rear right footpad and followed for 30 days. (**B**) **Mean weight change** to 7 dpi, (**C**) **Mean clinical score**, with the score reflecting the most severe signs observed for each mouse: no clinical signs (0), ruffled fur (1), hunching (2), limb weakness (3), limb paralysis (4), and paralysis with moribundity (5), (**D**) **Individual mouse viral RNA in blood** (RNAemia), (**E**) **Rate of neuroinvasion** based on viral RNA in the brain 7 dpi, (**F-J**) **Tissue SLEV RNA levels** 3 and 7 dpi, and (**K-O**): **Neutralizing antibody titers** in serum from blood collected 30 dpi from SLEV-inoculated (open squares) and mock-inoculated (filled circles) mice assayed by 80% plaque reduction neutralization test (PRNT_80_). The purple filled symbols in (I) show the 2 mice from which infectious SLEV was also detected. Each symbol represents one mouse, and bars show the mean and standard deviation. Each dot in B shows the mean for the entire cohort; each dot in C-D and F-O shows mean measurements for one animal; error bars show standard deviations. The dotted line in B shows the euthanasia endpoint. Ratios above data in F-J show the fraction of mice with detectable RNA for each tissue. The LOD is shown at the dotted line in D and F-J and was 0.9 log_10_ genome copies/ml or mg. Samples with SLEV RNA below the LOD are plotted at their measured value, below the LOD line, and were excluded from group means and statistical comparisons. Because the LOD varied between RT-qPCR plates, the line shown represents the mean across all plates, which explains why some values fall marginally above or below it. Endpoint titers for K-O are reciprocal serum dilutions; samples with no neutralization at the lowest dilution tested were assigned a titer of 20. Results are combined from three independent experiments with 22-25 mice per CC RIX line in total. Numbers at each time point are shown as denominators in panels F-J; these do not sum to the line total because the remaining mice in each group were euthanized at 30 dpi. There were no significant differences in mean weight, clinical score, RNAemia, or titers in most tissue 7 dpi, between any of the CC RIX (p>0.05, repeated measures ANOVA for RNAemia, mixed effects 2-way ANOVA for tissues). popLN is popliteal lymph node.

In contrast to CC 071 mice, all five CC RIX lines maintained their starting weight through 30 dpi (group mean data to 7 dpi in **Figure 2B**; individual mouse data to 30 dpi in **Supplementary Figure 3**) and showed no clinical signs (**Figure 2C**). Viral RNA was nonetheless detected in blood, peaking at 1-2 dpi at approximately 3-4 log_10_ genome copies/ml then declining by 4 dpi, with low-level RNAemia still detectable in some mice at 7 dpi (**Figure 2D**); this pattern contrasted with CC 071 mice that remained RNAemic beyond 4 dpi. Rates of neuroinvasion, measured as viral RNA in brain, varied across lines, ranging from 0/4 (0%) to 2/4 (50%) at 3 dpi across all groups, and 0/8 (0%) in 004 × 017 to 3/10 (30%) in 024 × 023 at 7 dpi (**Figures 2F-J**).

All five lines supported peripheral tissue infection, with viral RNA detected in the spleen and popliteal lymph node in nearly all mice at both 3 and 7 dpi and popliteal lymph node reaching up to 7 log_10_ genome copies/mg (**Figure 2F-J**). Statistical comparisons were not performed between lines on tissues 3 dpi due to group sizes of just four mice but we observed several trends. Mean splenic viral RNA in 024 × 023 and 041 × 012 mice trended higher (∼5.5 log_10_ genome copies/mg) compared with 005 × 001, 004 × 017, and 011 × 004 mice (∼3.5-4.5 log_10_ genome copies/mg). By 7 dpi, mean splenic SLEV RNA levels were ∼3.0-4.0 log_10_ genome copies/mg across all lines (p>0.05, mixed effects 2-way ANOVA). Popliteal lymph node spanned the widest range of SLEV RNA levels of the three tissues across groups, lines, and days (**Figure 2F-J)**; this describes the spread of the plotted distributions and was not tested statistically.

Brain viral RNA levels, where detected, were ∼2-4 log_10_ below those in the corresponding peripheral tissues. Neuroinvasion frequency showed no apparent relationship to viral RNA level in spleen and popliteal lymph node: at 7 dpi, neuroinvasion rates were 0% (0/8) in 004 × 017, 17% (1/6) in 011 × 004, 22% (2/9) in 041 × 012, 25% (2/8) in 005 × 001, and 30% (3/10) in 024 × 023, despite peripheral burdens comparable across lines. These proportions did not differ significantly among lines (p=0.61, Fisher-Freeman-Halton exact test), and the largest pairwise contrast, 0/8 in 004 × 017 versus 3/10 in 024 × 023, was also not significant (p=0.22, Fisher’s exact test). All 12 brain samples with detectable SLEV RNA were titrated for infectious virus by plaque assay. Only two were positive, with titers of 4.4 and 5.3 log_10_ PFU/mg, and both came from 024 × 023 mice with the two highest SLEV brain RNA levels measured in any line (**Figure 2I**). The remaining 10 SLEV RNA-positive brains yielded no infectious virus above the limit of detection, 1.5 log_10_ PFU/mg.

At 30 dpi, SLEV-inoculated mice of all five CC RIX lines had detectable neutralizing antibody, whereas none was detected in any mock-inoculated animal (**Figure 2K–O**). Detection was not uniform within lines: all mice in 011 × 004 had neutralizing antibody above the LOD, as did all but one in 005 × 001, whereas roughly a third of inoculated animals in 004 × 017, 024 × 023, and 041 × 012 remained at the LOD. Among mice with detectable antibody, mean titers were 140 in 005 × 001 and 150 in 011 × 004 and approximately three- to four-fold lower in 004 × 017, 024 × 023, and 041 × 012 (means of 40, 45, and 36). Neuroinvasion and neutralizing antibody were assessed in separate groups of mice: brains were collected at scheduled euthanasia 7 dpi, whereas neutralizing antibody was measured in mice followed to 30 dpi. As such, the two measures could not be compared at the level of individual mice. At the level of lines, however, 024 × 023 had the highest rate of neuroinvasion (3/10, 30%) and the lowest proportion of animals with detectable antibody (7/11, 64%), whereas for 011 × 004 and 005 × 001, in which neuroinvasion was less frequent, all (14/14, 100%) or nearly all mice (9/10, 90%) respectively, had detectable neutralizing antibody titers.

Together, these results show that CC RIX mice inoculated peripherally are susceptible to SLEV infection in the absence of clinical disease. All five lines developed peripheral infection and generated neutralizing antibody. Viral RNA was detected in the brain in a subset of animals in four of five lines at 7 dpi, and infectious virus was recovered from the brains of two mice that did not lose weight or develop clinical signs. Neuroinvasion frequency was not predicted by the magnitude of peripheral viral burden, which was comparable across lines by 7 dpi, but varied by line: 024 × 023 had a marginally higher rate of neuroinvasion (3/10, 30%) than the other lines. This line also had the highest brain viral RNA levels, the only culture-positive brains, and the lowest proportion of animals with detectable neutralizing antibody, whereas 004 × 017 showed no neuroinvasion at 7 dpi despite equivalent peripheral infection. Neuroinvasion rates were similar for the three intermediate lines, so the apparent line dependence rests on the contrast between these two extremes, which was not statistically significant (p=0.22, Fisher’s exact test). These CC lines therefore provide a model in which SLEV neuroinvasion and clinical disease are experimentally separable, and in which variation in neuroinvasion is not explained by peripheral viral load.

### Early brain interferon alpha expression is higher in CC RIX mice without neuroinvasion

To determine whether interferon pathway activation distinguished mice that restricted neuroinvasion, we compared serum (3 dpi), spleen, popliteal lymph node, and brain gene expression in mice with or without SLEV RNA in the brain at 3 (**Figure 3A-C**) and 7 dpi (**Figure 3D-F**; individual mouse data in **Supplementary Figure 4**). Tested genes were interferon regulatory factor 3 *(Irf3),* interferon regulatory factor 7 *(Irf7),* retinoic acid-inducible gene I *(Rigi),* interferon alpha *(Ifna),* interferon beta *(Ifnb),* and interferon gamma *(Ifng)*. Expression of these genes was induced relative to mock-inoculated mice in most tissues and genes but varied between individual mice. At 3 dpi, no gene differed between groups in serum (not shown), spleen, or popliteal lymph node. In brain, however, *Ifna* expression was significantly higher in mice without neuroinvasion than in those with detectable brain viral RNA (p=0.0221, two-way ANOVA), with mean log_2_ fold changes of 5.1 and 0.5, respectively; the remaining five genes did not differ. At 7 dpi, no gene expression level differed between groups in any tissue (p>0.05, two-way ANOVA). These data are consistent with, but do not prove, a role for type I interferon in limiting SLEV neuroinvasion.

**Figure 3.**
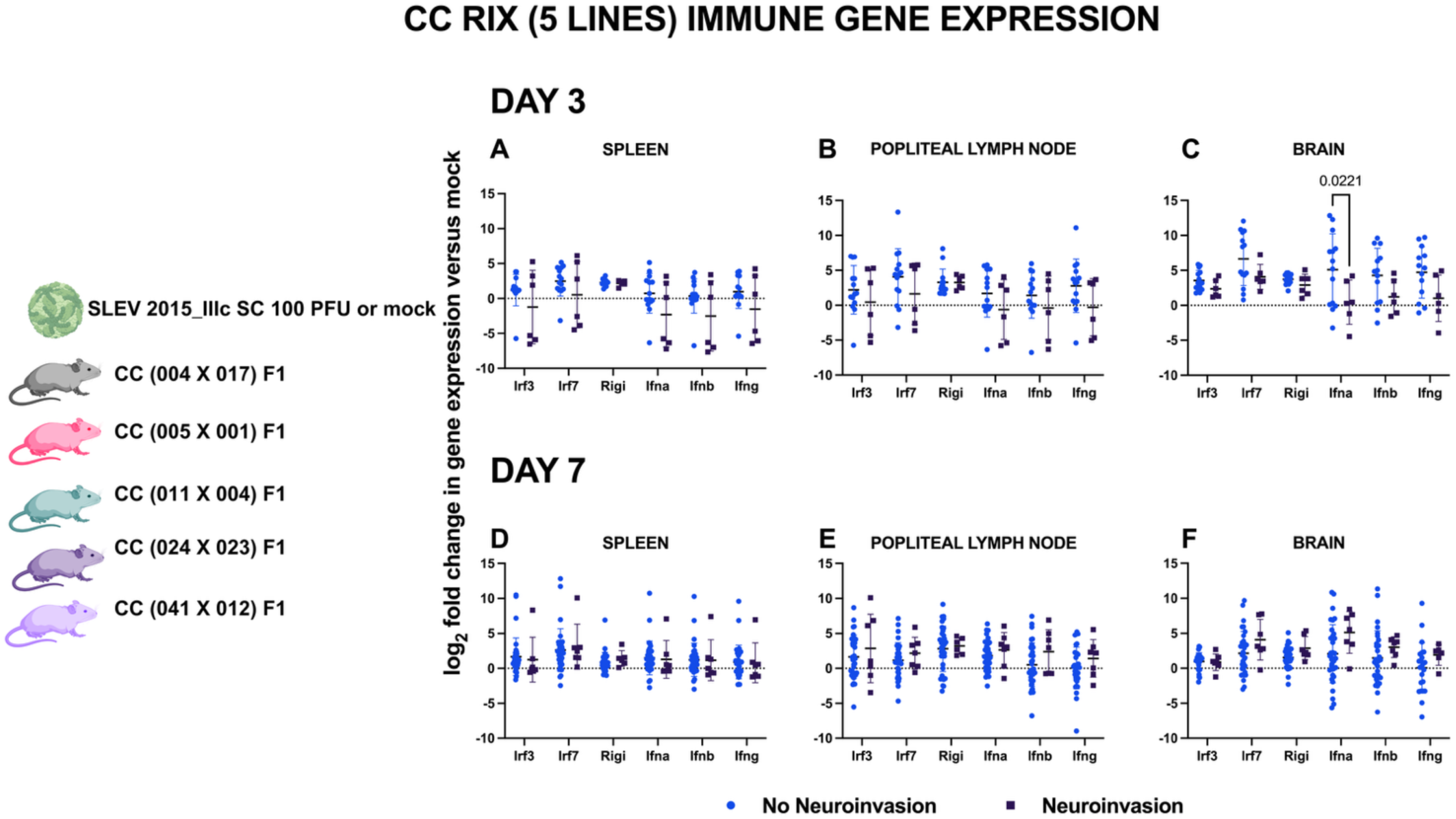
Interferon pathway gene expression in CC RIX mice with and without SLEV neuroinvasion. Expression of *Irf3*, *Irf7*, *Rigi*, *Ifna*, *Ifnb*, and *Ifng* were measured by RT-qPCR in spleen, popliteal lymph node, and brain at **(A-C)** 3 dpi and **(D-F)** 7 dpi. Mice are grouped by whether SLEV RNA was detected in the brain (purple squares, neuroinvasion) or not (blue circles, no neuroinvasion). Data are expressed as fold change relative to mock-inoculated controls, normalized to the housekeeping gene *Actb* and calculated by the 2^−ΔΔCt method, then log_2_-transformed; the dotted line at 0 indicates no change relative to mock. Each symbol represents one mouse, and bars show mean ± standard deviation. Four mice per CC RIX line were evaluated at 3 dpi and 6-10 per line at 7 dpi. Groups were compared within each gene by two-way ANOVA / mixed-effects model with Šídák’s correction for multiple comparisons and six comparisons per family. Adjusted p values are shown for the significant comparison; all others were not significant (p>0.05).

### CC RIX 024 × 023 inoculated with historic and contemporary SLEV show similar RNAemia kinetics but differ in magnitude

Among the CC RIX lines screened, 024 × 023 had the highest frequency of neuroinvasion. We therefore selected this line to evaluate whether a historical SLEV strain isolated before the disappearance of SLEV from California in 2003 and strains after the 2015 re-emergence differ in replication and dissemination in blood, spleen, popliteal lymph node, and brain. Mice were inoculated with 100 PFU with a strain representing the SLEV lineage detected in California before 2003 (2003_V) or with one of five genotype III strains isolated after re-emergence from 2016-2023 (2016_IIId, 2017_IIIa, 2022_IIId, 2023_IIIa, 2023_IIId) (**Figure 4A**).

**Figure 4.**
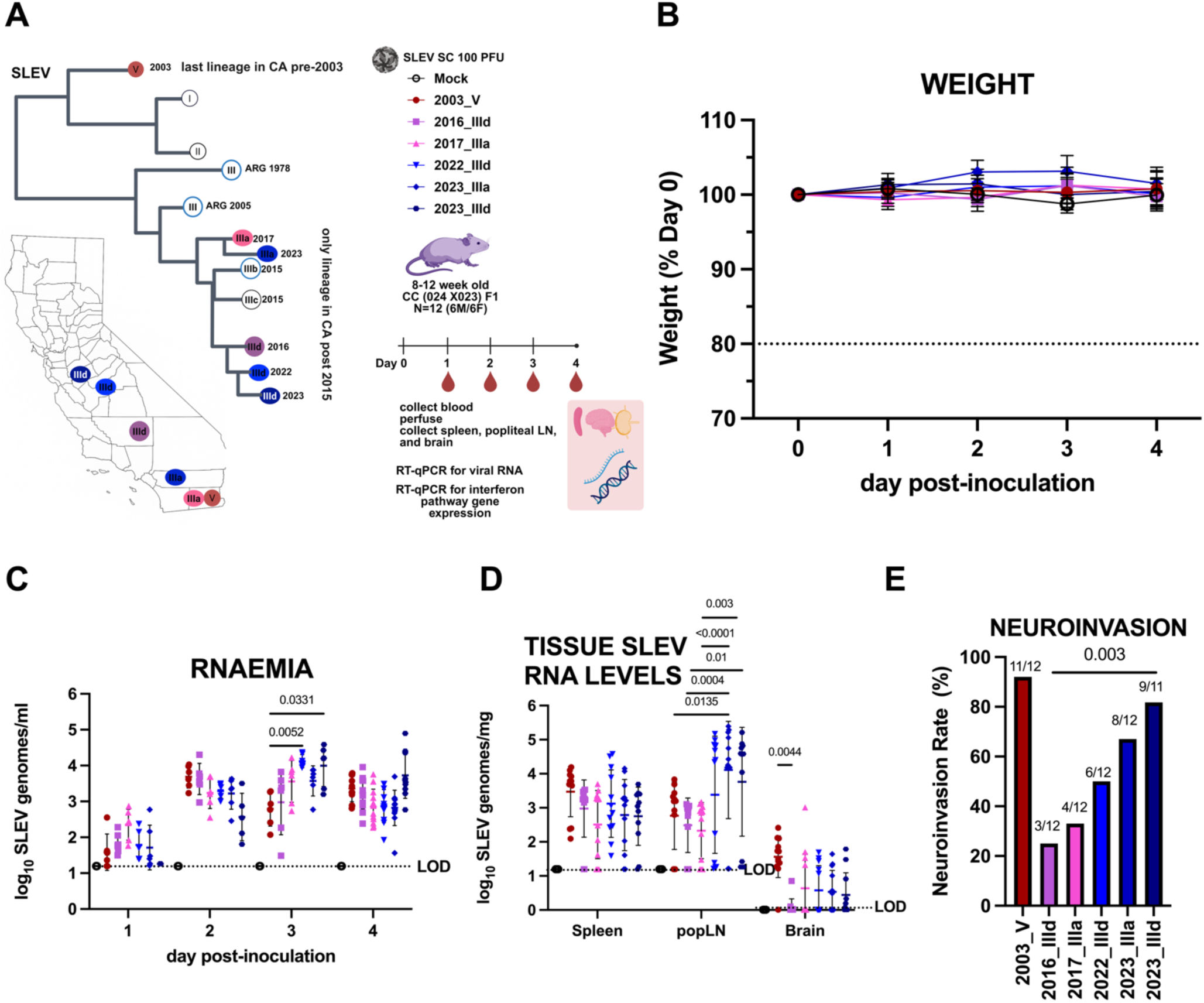
**Comparison of historical and contemporary SLEV strains in CC (024 × 023) F1 mice**. **(A) Experimental design** and phylogenetic relationships and California collection locations of the SLEV strains used, spanning the last strain detected in California before the 11-year absence (2003_V) and genotype III strains isolated after the 2015 re-emergence (2016_IIId, 2017_IIIa, 2022_IIId, 2023_IIIa, 2023_IIId). The phylogenetic tree is a schematic representation of prior phylogenetic analyses (32). Eight- to 12-week-old CC (024 × 023) F1 mice (N=12 per group, 6 male and 6 female) were inoculated subcutaneously with 100 PFU of each strain or with mock inoculum. Blood was collected on 1, 3, and 4 or 2 and 4 dpi, and spleen, popliteal lymph node, and brain were collected at 4 dpi after perfusion to remove circulating viral RNA. **(B) Mean weight change** expressed as a percentage of day 0 weight; the dotted line indicates the 80% euthanasia criterion. **(C) SLEV RNA levels in blood** of individual mice 1-4 dpi. **(D) SLEV RNA in spleen, popliteal lymph node (popLN), and brain**, 4 dpi. **(E) Rates of neuroinvasion**, measured as SLEV RNA detection in brain tissue. In C-D, each symbol represents one mouse, the bars show mean ± standard deviation, and the dotted lines indicates the LODs. Samples with measurements below the LOD are plotted at the LOD line rather than at their measured value and were excluded from group means and statistical comparisons. This differs from Figure 2, where below-LOD values are plotted at their measured values because the LOD shown there is a mean across plates. Ratios above bars in E show number of SLEV RNA positive brains divided by the total number of mice in the group. SLEV RNA levels in C and D were compared by two-way ANOVA / mixed-effects model with strain and day or tissue as factors and Šídák’s correction for multiple comparisons, each strain being compared with every other strain within a day or tissue. Adjusted p values are shown for significant comparisons (p<0.05); all others were not significant. Neuroinvasion frequencies in E were compared across strains by the Fisher-Freeman-Halton exact test, and the trend across contemporary strains was assessed by the Cochran-Armitage test for trend. One brain from a mouse inoculated with 2023_IIId was damaged and was therefore not evaluated. Panels B and C are reproduced from (31).

Weight remained stable for all groups over the four-day course of infection (**Figure 4B**), consistent with the subclinical phenotype of this CC RIX line. All strains produced detectable RNAemia at 2 or 3 dpi and persisting through 4 dpi (**Figure 4C**). At 3 dpi, 2022_IIId and 2023_IIId reached significantly higher blood viral RNA levels than 2003_V (p=0.0052 and p=0.0331, respectively, two-way ANOVA). Spleen viral RNA levels did not differ among strains (p>0.05, two-way ANOVA).

### More recent SLEV genotype III strains replicate to higher levels in the draining lymph node of CC RIX 024 × 023 mice

In the popliteal lymph node, the two strains isolated in 2023 reached significantly higher levels than some earlier isolates (**Figure 4D**): strain 2023_IIIa exceeded 2017_IIIa by mean levels of 2.0 log_10_ genomes/mg (p<0.0001), 2016_IIId by 1.7 log_10_ (p=0.0004), and 2003_V (2.8) by 1.4 log_10_ (p=0.0135). Similarly, 2023_IIId exceeded 2017_IIIa by 1.6 log_10_ (p=0.003) and 2016_IIId by 1.3 log_10_ (p=0.01, all two-way ANOVA / mixed-effects model). The 2022_IIId strain was intermediate and did not differ significantly from any other strain, and the two 2023 strains did not differ from each other (p=0.9). The historic 2003 strain did not behave as a uniformly low-replicating strain: it was intermediate in the draining lymph node, differing significantly only from 2023_IIIa and not from 2016_IIId (p=0.9), 2017_IIIa (p=0.8), 2022_IIId (p=0.6), or 2023_IIId (p=0.1). Replication in the draining lymph node was therefore higher for the most recently isolated genotype III strains than for those collected in 2016 and 2017, reaching mean viral RNA levels roughly 20- to 100-fold greater. Higher lymph node replication is therefore not a general property of genotype III relative to the genotype V strain that preceded it in California but is instead limited to the most recently isolated genotype III strains. The two high-replicating strains share no amino acid differences that separate them from the other four. Instead, each carries a few unique substitutions: 2023_IIIa (PX678852.1) at E N162S, NS1 T288I, NS2A I154F, NS2A A206V, and NS3 K399R; and 2023_IIId (PX678853.1) at NS4A T66A, NS4B F26S, NS4B Q65H, and NS5 V888A. The other four strains were 2003_V (PX678850.1), 2016_IIId (MN233315.1), 2017_IIIa (MN233313.1), and 2022_IIId (PX678851.1) (31). Positions are numbered within the mature protein, against the gap-free 2022_IIId polyprotein (PX678851.1, 3,429 aa). Strain 2003_V carries one additional alanine after the residue corresponding to F2292, and the 2016_IIId and 2017_IIIa records carry ambiguous residues at the two positions corresponding to D2299; neither overlaps a reported site. The two high-replicating strains also differed from each other at three additional positions (NS3 550, NS4B 22, and NS4B 31; polyprotein positions 2049, 2288, and 2297), but at each of these the variant residue was also present in one or more of the other strains.

### Neuroinvasion increases with time since isolation for contemporary SLEV strains

The six SLEV strains showed variable rates of neuroinvasion. Neuroinvasion frequency was 11/12 (92%) for 2003_V, 3/12 (25%) for 2016_IIId, 4/12 (33%) for 2017_IIIa, 6/12 (50%) for 2022_IIId, 8/12 (67%) for 2023_IIIa, and 9/11 (82%) for 2023_IIId (**Figure 4E**), and differed significantly among strains (p=0.003, Fisher-Freeman-Halton exact test). Strain 2003_V was the most neuroinvasive, and among contemporary strains the frequency increased with year of isolation. The increase in neuroinvasion for contemporary 2016 to 2023 isolates was statistically significant by the Cochran-Armitage test for trend (p=0.003). Logistic regression with year of isolation as a continuous predictor gave an odds ratio of 1.30 per year (95% CI 1.08 to 1.57, p=0.005). Brain RNA levels for 2003_V were higher than those for 2016_IIId (p=0.0044, two-way ANOVA); no other comparisons differed significantly (p>0.05).

### Immune response gene expression does not correlate with protection from SLEV neuroinvasion in CC RIX 024 × 023 mice

To determine whether innate immune gene expression distinguished CC RIX 024 × 023 mice with versus without neuroinvasive SLEV, we compared log_2_ fold change in expression of interferon response genes relative to mock-inoculated controls in spleen (**Figure 5A**), popliteal lymph node (**Figure 5B)**, and brain (**Figure 5C**, individual mouse data in **Supplementary Figure 5)** 4 dpi, stratified by neuroinvasion status. Expression of no gene differed significantly between neuroinvaded and non-neuroinvaded animals in any tissue (p > 0.05, two-way ANOVA / mixed-effects model with Šídák’s correction. Gene expression instead varied by tissue. In the popliteal lymph node, *Rigi* was the only gene consistently induced above mock levels (median log_2_ fold change 3.4 in non-neuroinvaded and 1.8 in neuroinvaded animals), whereas *Irf3*, *Ifna*, *Ifnb*, and *Ifng* were reduced relative to mock. In spleen, no gene was consistently induced; *Irf3* and *Irf7* approximated mock levels, and *Rigi*, *Ifna*, *Ifnb*, and *Ifng* were reduced. Brain showed the least perturbation among the induced genes, with *Irf3, Irf7*, and *Rigi* near mock levels. *Ifna, Ifnb*, and *Ifng* were reduced by approximately 3 to 4.5 log_2_, corresponding to roughly 8- to 20-fold lower expression than in mock-inoculated animals. Thus, although SLEV infection produced tissue-specific changes in interferon pathway gene expression, and most notably *Rigi* induction restricted to the draining lymph node and broad *Ifng* suppression across all three tissues, none of these changes predicted whether SLEV RNA reached the brain.

**Figure 5.**
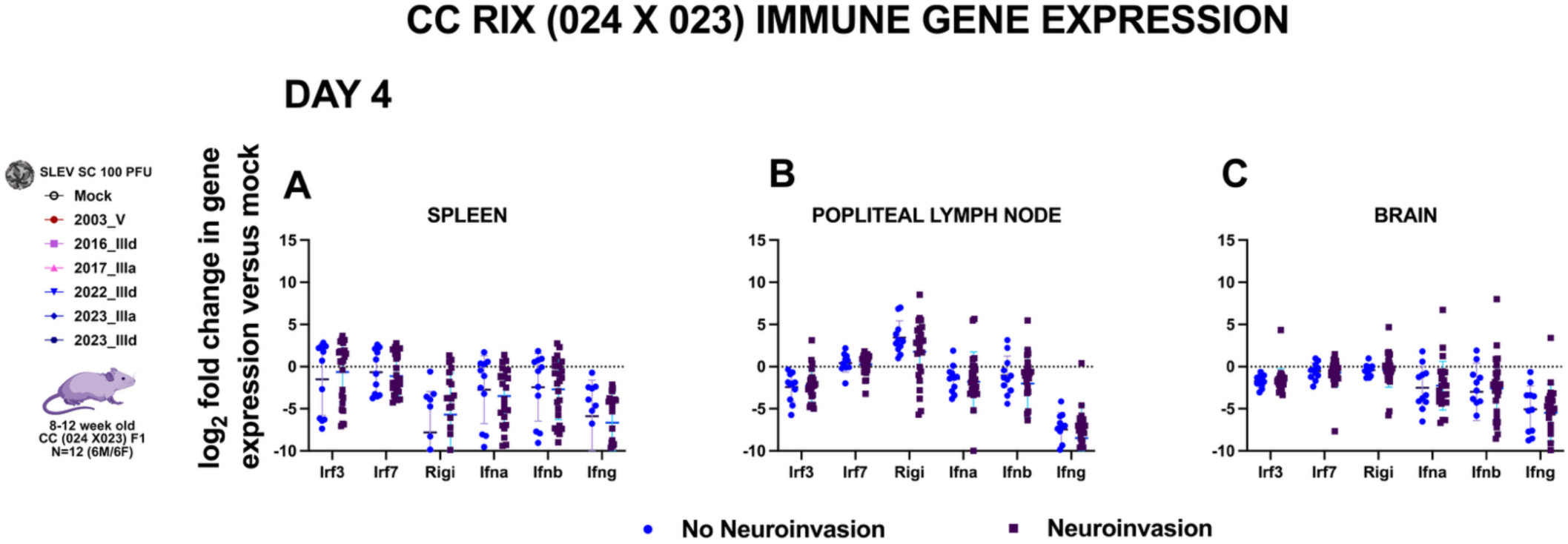
Interferon pathway gene expression in CC RIX 024 × 023 mice with and without SLEV neuroinvasion 4 dpi. Expression of *Irf3*, *Irf7*, *Rigi*, *Ifna*, *Ifnb*, and *Ifng* was measured by RT-qPCR in (**A**) spleen, (**B**) popliteal lymph node, and (**C**) brain of CC RIX 024 × 023 mice 4 dpi following subcutaneous inoculation with 100 PFU of one of six historical or contemporary SLEV strains. Mice are pooled across strains and grouped by whether SLEV RNA was detected in the brain (neuroinvasion) or not (no neuroinvasion). Data are expressed as fold change relative to mock-inoculated controls, normalized to the housekeeping gene *Actb*, calculated by the 2^−ΔΔCt^ method and then log_2_-transformed; the dotted line at 0 indicates no change relative to mock, values above it indicate induction and values below it indicate reduction. Each symbol represents one mouse, and bars show mean ± standard deviation. Twelve mice per strain group were evaluated; one brain from a mouse inoculated with 2023_IIId was damaged, so the group size for that strain was 11. The absence of statistical designations indicates that no gene differed significantly between neuroinvaded and non-neuroinvaded mice in any of the tissues with p>0.05. Groups were compared within each gene by two-way ANOVA / mixed-effects model with Šídák’s correction for multiple comparisons and six comparisons per family. popLN is popliteal lymph node.

### Gene expression at an individual level identifies trends in response to SLEV infection

Although group-level comparisons revealed no differences, because CC RIX mice have greater genetic diversity than conventional inbred strains, we also examined whether gene expression associated with viral RNA levels within individual animals. Individual mice varied considerably in the magnitude of gene induction. Broadly, we observed several patterns at 7 dpi (**Supplementary Figure 4**). In CC RIX 004 × 017, induction of *Irf3, Irf7,* and *Rigi* in the spleen was greatest in the individual with the lowest SLEV RNA titer, and induction of *Irf3* and *Rigi* in the popliteal lymph node was greatest in the individual with the second lowest titer. In CC RIX 005 × 001, induction of *Rigi* in the spleen was increased in the individual with the lowest titer, and *Irf3* was increased in the individual with the second lowest titer in the popliteal lymph node. In CC RIX 011 × 004, we observed greater *Irf7* induction in the mouse with the second lowest titer in the spleen only, and no pattern in the other tissues. In CC RIX 024 × 023, *Irf7* induction was observed in the individual with the highest SLEV RNA titer in the spleen, in contrast to the other lines, and *Irf3* was increased in the individual with the second lowest titer in the popliteal lymph node, in line with the previous lines. CC RIX 041 × 012 had no clear patterns at the individual level. These observations suggest that individual CC RIX mice vary in their immune response to infection.

### Interferon pathway gene expression is inversely associated with SLEV RNA levels 3 dpi

The comparisons above treat neuroinvasion as a binary outcome and therefore discard information about how much viral RNA was detected in each tissue, which may affect the likelihood of neuroinvasion. To incorporate viral RNA burden into the analyses, we next fitted linear models in which the log_2_ fold change in expression of each interferon pathway gene was the dependent variable and SLEV RNA level was a continuous predictor (**Figure 6A**), with tissue and CC RIX line included as categorical factors to account for tissue-specific expression patterns and line effects described above. At 3 dpi, the mice with tissues with the highest SLEV RNA had the lowest induction of interferon pathway genes, and the adjusted slope was negative for all six genes: *Irf3* (p=0.032) (**Figure 6B**), *Irf7* (p=0.041) (**Figure 6C**), *Rigi* (p<0.001) (**Figure 6D**), *Ifna* (p=0.035) (**Figure 6E**), *Ifnb* (p=0.044) (**Figure 6F**), and *Ifng* (p=0.031, all nominal p values uncorrected for the six genes tested) (**Figure 6G**). Applying the Šídák’s correction used for ANOVA (adjusted α=0.0085), only *Rigi* remains significant. *Rigi* showed the strongest single-gene association (partial R^2^=0.263, p=0.0001), consistent with its being the only gene consistently induced above mock levels in the draining lymph node. Pooled across the six genes, the association was weaker (R^2^=0.13, p=0.006). The inverse association was specific to the early (3 dpi) time point. No comparable relationship was present at 7 dpi in the same animals (**Supplementary Figure 6**), nor at 4 dpi in the cohort of CC RIX 024 × 023 used for the SLEV strain comparison experiment (**Supplementary Figure 7**).

**Figure 6.**
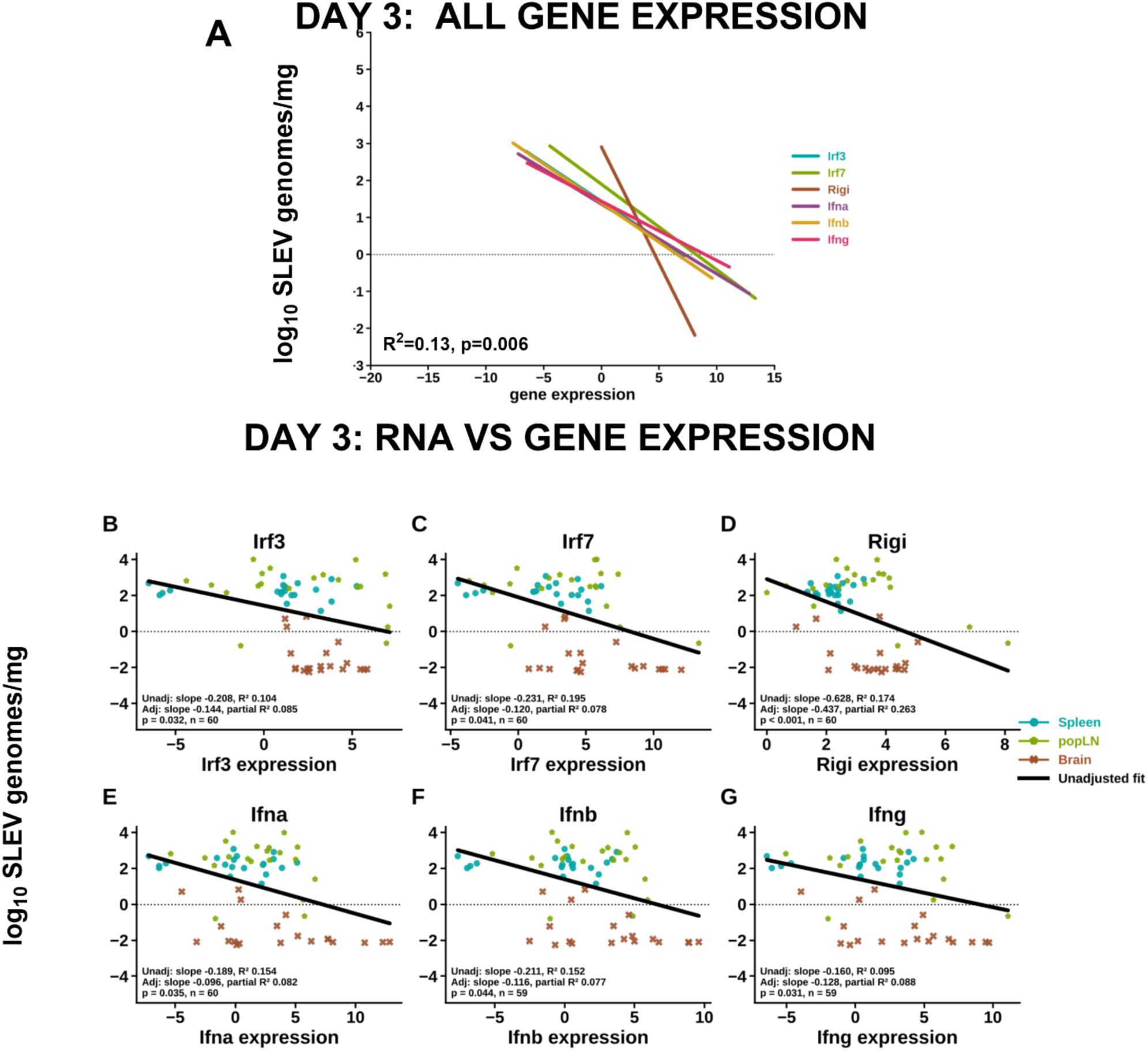
Interferon pathway gene expression is inversely associated with SLEV RNA level in CC RIX F1 mice 3 dpi. Linear regression of log_2_ fold change in gene expression on SLEV RNA in the context of categorical factors in CC RIX mice 3 dpi, with tissue and CC RIX line as categorical factors. All CC RIX mice used were included in analyses. (**A**) Regression lines for all six genes overlaid. (**B-G**) Individual gene panels: (**B**) *Irf3*, (**C**) *Irf7*, (**D**) *Rigi*, (**E**) *Ifna*, (**F**) *Ifnb*, and (**G**) *Ifng*. Each symbol represents one tissue from one mouse. Spleen is shown in teal circles, popliteal lymph node in green hexagons, and brain in brown crosses. The black lines show the unadjusted simple linear regression of gene expression on SLEV RNA, which ignores the categorical factors. Reported p values are from two-sided t tests of the SLEV RNA coefficient in the adjusted model; partial R^2^ is the proportion of residual variance explained by SLEV RNA after accounting for tissue and line.

## DISCUSSION

We established an immunocompetent CC mouse model of peripheral SLEV infection that captures the range of outcomes observed in humans, from asymptomatic infection to severe neurologic disease. We also observed neuroinvasion without clinical signs. The same dose of the same strain killed CC 071 within 9 days while leaving five CC RIX lines outwardly healthy for 30 days, in some cases with infectious virus in the brain. Viral strain shaped tissue distribution and neuroinvasion frequency, although no strain produced clinical disease. Early brain *Ifna* expression was the only measured correlate of restricted CNS entry. The model therefore dissociates neuroinvasion from overt clinical disease and shows that host genetic background and viral strain each shape SLEV tissue distribution.

Existing SLEV mouse models capture primarily the severe end of SLEV disease. Swiss albino mice have been used to characterize viral tropism and neurohistopathology, but these studies used intracranial inoculation, which bypasses peripheral infection and so cannot assess neuroinvasion (44). Studies in SV129 mice that addressed the role of interferon in SLEV disease likewise used intracranial inoculation (44), bypassing the dissemination steps that precede CNS entry and that are critical to protection from CNS disease in WNV (45, 46). A 2025 study showed that C57BL/6 mice inoculated subcutaneously in the footpad develop viremia and detectable SLEV in the brain without mortality or significant weight loss (18). C57BL/6 mice therefore resemble the CC RIX lines described here, rather than CC 071. The distinction is not that CC 071 permit neuroinvasion while C57BL/6 do not, but that CC 071 convert neuroinvasion into fatal encephalitis, whereas C57BL/6 and the five CC RIX lines control it. The CC panel adds the lethal end of the spectrum and the genetic contrast between lines that survive neuroinvasion and a line that does not. Because most flavivirus infections likely never become neuroinvasive, a model built on peripheral inoculation of an immunocompetent host with low-passage virus at a mosquito-relevant dose (36) is a useful tool for defining how host and viral factors shape the full spectrum of disease. The most consequential feature of the CC RIX lines is that SLEV neuroinvasion and clinical disease were separable. The two outcomes also differ in where viral RNA replication is detected. In CC 071 mice, brain SLEV RNA exceeded levels in spleen and popliteal lymph node by 2 to 3 log_10_ (**Figure 1E**), whereas across the CC RIX lines brain levels were 2-4 log_10_ lower than the periphery (**Figure 2F-J**). This inversion of the tissue gradient indicates two distinct disease states rather than two points on one severity scale: in CC 071, lethal disease is accompanied by brain viral RNA beyond anything measured in the periphery, while subclinical neuroinvasion in the CC RIX lines represents limited CNS entry against a larger peripheral burden. Twelve animals had detectable brain SLEV RNA without weight loss or clinical signs, and in two 024 × 023 mice infectious virus was recovered from brain at 5.3 and 4.4 log_10_ PFU/mg (titers within the range measured in moribund CC 071 mice) in animals that appeared healthy throughout. Brain SLEV RNA may reflect virus that entered the CNS and was then controlled. Alternately, part of the signal may derive from residual viral RNA in the cerebral vasculature despite perfusion, or from input RNA carried by infiltrating cells rather than from productive CNS replication. We favor controlled CNS entry because detection was not uniform among animals with comparable peripheral viral burden, which a perfusion or contamination artifact would not predict.

SLEV is diagnosed almost exclusively in patients with neurologic illness, so most infections are likely asymptomatic or produce a nonspecific febrile illness indistinguishable from WNV, which co-circulates in SLEV-endemic areas of the US (15, 16). Our data raise the possibility that CNS entry occurs in some human infections without producing recognized neurologic disease. Because neuroinvasion cannot be assessed directly in people, a genetically diverse mouse model in which the two outcomes are separable offers a practical route to the host determinants that distinguish them.

The contrast between CC 071 and the CC RIX lines aligns with what is known about flavivirus susceptibility in the CC. CC 071 is broadly susceptible to neuroinvasive flaviviruses including WNV and POWV (19, 21, 24), and that susceptibility has been attributed to an *Irf3* variant that impairs type I interferon induction (23). Uniform lethal SLEV disease across four strains is consistent with the same mechanism, in which the host deficiency is permissive enough that viral strain is irrelevant. We measured *Irf3* expression in the CC RIX lines and found it inversely associated with viral RNA magnitude 3 dpi. We did not genotype *Irf3*. *Oas1b*, a dominant flavivirus restriction factor that segregates among the CC founders and shapes both WNV and Zika virus outcomes in CC (23, 25), is a second unassessed determinant and a candidate explanation for the line-dependent neuroinvasion we observed.

Within the CC RIX panel, 024 × 023 was distinctive in several ways: the (marginally) highest frequency of neuroinvasion, the only culture-positive brains, and the lowest proportion of animals with detectable neutralizing antibody. The co-occurrence of the most frequent neuroinvasion with the weakest humoral response suggests that humoral immunity limits SLEV dissemination to the CNS in this line, a prediction testable by passive transfer of immune serum or B cell depletion. Because neuroinvasion and neutralizing antibody were assessed in separate groups of mice, brains collected 3 or 7 dpi and antibody measured 30 dpi, the two measures could not be paired within individual animals, so this association holds at the level of lines and not individual mice.

Expression of the six interferon response genes did not distinguish animals with or without neuroinvasion in spleen or popliteal lymph node at any time point, nor in brain 7 dpi, nor in any tissue 4 dpi in 024 × 023. The one exception was brain *Ifna* 3 dpi, which was higher in mice without detectable brain viral RNA than in those with it. Type I interferon reaching the CNS in response to peripheral infection may establish an antiviral state that prevents SLEV from seeding there. Alternatively, animals without viral RNA detected in the brain may have experienced brief viral entry that was controlled below the detection limit of the RNA assay and that itself induced *Ifna*. The timing favors the first interpretation: the difference was present 3 dpi and absent 7 dpi, whereas interferon induced by undetected CNS virus would be expected to persist or increase. Across tissues and CC RIX lines 3 dpi, the expression of every gene we measured declined as SLEV RNA level rose. Early interferon induction may restrict SLEV replication, so that animals and tissues mounting the strongest response accumulate the least viral RNA. Alternatively, SLEV may antagonize interferon induction in proportion to the level it attains, such that high viral RNA is the cause, rather than the consequence, of low expression. That the association was present 3 dpi and absent 7 dpi, by which time peripheral viral RNA had converged across lines, indicates that the effect is established early after inoculation.

The direction of interferon pathway gene expression relative to mock differed by harvest day: genes were induced at 3 and 7 dpi, whereas many were reduced at 4 dpi. Baseline expression was stable across experiments, so this is not an artifact of normalization. The 4 dpi animals were a single line given six SLEV strains isolated in 2003 and 2016-2023 whereas the 3 and 7 dpi animals spanned five lines given one strain. Strain and host background are therefore confounded with collection day, and we cannot say which drives the reversal. The association between viral RNA and expression seen at 3 dpi was absent at 4 dpi, so the reduction at 4 dpi cannot be attributed to viral load.

That SLEV causes rapid lethal disease in IFNAR knockout and AG129 mice (17, 47) establishes that type I and type II interferon signaling is required for survival. Our findings add that in an immunocompetent host, the magnitude of induction of six upstream pathway components does not separate animals in which virus reaches the brain from those in which it does not. Induction of these components may be near-saturating in immunocompetent mice, with outcome-determining variation lying downstream among interferon-stimulated effectors such as the *Ifit* family, the *Oas* genes including *Oas1b*, *Isg15*, and *Rsad2*, none of which we measured. The tissue-specific patterns we observed support looking there: *Rigi* induction was confined to the draining lymph node, while *Ifng* was reduced relative to mock across all three tissues, a pattern suggesting compartmentalized sensing and active viral interference rather than a graded antiviral response.

The strain comparison in CC RIX 024 × 023 shows that re-emergent genotype III SLEV is not uniformly more replicative than the genotype V line that preceded it in California. In the draining lymph node, the two 2023 isolates reached viral RNA levels 20- to 100-fold higher than the 2016 and 2017 isolates, whereas 2003_V was intermediate and differed significantly only from 2023_IIIa. Higher lymph node replication therefore tracks with isolation date within genotype III rather than with genotype itself, arguing against a single founding-strain property acquired at the 2015 introduction (7, 10, 11) and for continued change during the subsequent decade of persistence in California (8, 9). Whether that change reflects adaptation to avian reservoir hosts, adaptation to *Culex* vectors (31), or drift in a persisting population cannot be resolved with six strains in one mouse line, where the lymph node phenotype is best read as a correlate of dissemination efficiency, not of increased virulence. RNAemia was highest 2 dpi for 2003_V, 2016_IIId, and 2017_IIIa, but at 3 dpi for 2022_IIId, 2023_IIIa, and 2023_IIId (caveat: because mice were assigned to one of two staggered bleed schedules, the 2 and 3 dpi values within each group come from different animals). If lymph node replication tracked this shift, the earlier-peaking strains may have peaked before 4 dpi and been declining when tissues were collected at the single collection point. Their lower lymph node levels would then reflect sampling time rather than replicative capacity. Extraneuronal flavivirus replication is confined to a narrow early window. WNV replicates in the draining lymph nodes and spleen over the first four days after subcutaneous inoculation before CNS seeding (47), placing our 4 dpi collection at the boundary of this phase. SLEV strains also differ in time to disease onset in infant mice (48).

The historical 2003_V strain was the most neuroinvasive of the six despite only intermediate lymph node replication. Among contemporary strains, neuroinvasion rose with isolation year. Efficient lymph node replication therefore does not account for CNS entry. Brain tissue here was collected 4 dpi, whereas the CC RIX screen showed that neuroinvasion is detectable 7 dpi and that earlier brain viral RNA sits close to the limit of detection. The design therefore compares peripheral replication well but does not adequately test strain differences in neuroinvasion.

All five CC RIX lines generated neutralizing antibody by 30 dpi while no mock-inoculated animal did, consistent with the antibody-mediated clearance critical for resolving WNV infection of the CNS (45, 46, 49). WNV convalescent human sera also neutralize SLEV (18), consistent with a comparable protective role. The line-specific inverse relationship between neuroinvasion frequency and the proportion of animals with detectable neutralizing antibody makes humoral control a tractable hypothesis, but the contributions of B cell and T cell responses to differences in SLEV severity remain unstudied.

Our study has limitations. First, we tested a single historical strain, so we cannot tell whether the properties of 2003_V are representative of pre-2015 California SLEV or particular to that isolate; more historical isolates would be needed to determine whether SLEV has changed over time. Second, the strain comparison rests on one collection time point, 4 dpi, which precedes the window in which neuroinvasion is reliably detectable and therefore likely underestimates strain differences in CNS entry. Third, neuroinvasion frequencies rest mostly on viral RNA, which was discordant with infectious virus in brain, so they are upper bounds on CNS infection. Conversely, because brains in the CC RIX screen were collected no later than 7 dpi, they are also lower bounds on cumulative neuroinvasion, and peripheral viral RNA did not predict which mice would later permit CNS entry. Fourth, the rise in neuroinvasion with isolation date should not be read as adaptation of a single founder, since strains were selected to span California’s temporal and geographic range. Fifth, the gene expression analysis used a six-gene panel on bulk homogenates and we performed no histopathology or *in situ* localization, so neither cell type, protein-level production, downstream effectors, nor the cellular distribution of SLEV in brain was resolved. Sixth, the five CC RIX lines were selected for prior WNV susceptibility (19), which may bias toward flavivirus-permissive backgrounds and samples little of CC genetic space. Seventh, group sizes were unequal because experiments were batched by litter availability, and the 3 dpi frequencies rest on four animals per line, so those rates are imprecise. Finally, we used a single dose and a single inoculation route.

Our future priorities are to extend the strain comparison to 7 dpi so neuroinvasion can be compared across strains, to screen a broader CC panel genotyped at *Irf3* and *Oas1b* to map the host determinants of line-dependent neuroinvasion, to localize SLEV in brain to establish whether RNA detection in clinically normal animals reflects CNS replication, and to measure interferon-stimulated effectors rather than upstream sensors alone. Because no SLEV vaccine or antiviral exists and surveillance detects chiefly the severe end of the human disease spectrum, a model reproducing the subclinical outcomes that dominate human infection is a prerequisite for understanding which infections progress to encephalitis.

## AUTHOR CONTRIBUTIONS

Conceptualization: MAFR, LLC

Data Curation: MAFR, LLC

Formal Analysis: MAFR, LLC

Funding Acquisition: LLC

Investigation: MAFR, TC, LLC

Methodology: MAFR, LLC

Project Administration: LLC

Resources: LLC

Supervision: LLC

Validation: MAFR, LLC

Visualization: MAFR, LLC

Writing-Original Draft Preparation: MAFR, LLC

Writing-Review and Editing: MAFR, HL, TC, AKP, LLC

## ACKNOWLEDGEMENTS

We thank the staff from Fresno Westside Mosquito Abatement District, Coachella Valley Mosquito and Vector Control District, Kern Mosquito and Vector Control District, and Merced County

Mosquito Abatement District for providing mosquito samples. We thank Dr. Xiner Zhou and Dr. Octavio Giayetto for their advice on statistical tests. We thank the Davis Arbovirus Research and Training surveillance team including Anil Singapuri and Sunny Lee for providing SLEV RNA detection data and SLEV positive mosquito pools for use in this project. We thank Rachel Lynch and Ginger Shaw at the UNC SGCF for their assistance breeding and procuring the mice.

